# Prophage 3-encoded small DagJ protein protects *Pseudomonas putida* against *Illiduovirus* jumbo phages

**DOI:** 10.64898/2026.12.11.773470

**Authors:** Sirli Rosendahl, Andres Ainelo, Age Brauer, Anita Lipu, Hedvig Tamman, Rita Hõrak

## Abstract

Bacteria live under constant threat of infection by their viral pathogens – bacteriophages. This has led to the evolution of various phage defense systems that protect bacteria. Even though the identification and characterization of phage defense systems has accelerated rapidly in recent years, their diversity remains far from fully explored. Prophages and other mobile genetic elements are hotspots for anti-phage systems, contributing to the survival of the host bacterium during phage predation. One such example is prophage 3 of *Pseudomonas putida* PaW85 that protects the host against *Illiduovirus* jumbo phages via an unknown mechanism. Here, we identified a prophage 3-encoded small gene, PP_5516, as the sole immunity factor against jumbo phages, and thus we named it DagJ (<u>d</u>efense <u>ag</u>ainst jumbo phages). Data indicate that DagJ blocks the phage infection cycle at the early stages by inhibiting transcription of the jumbo phage genes. Transcriptome analysis also shows that *Illiduovirus* jumbo phage infection induces largely similar gene expression reprogramming in both wild-type and *dagJ* deletion strains, indicating a similar initial host takeover by the phage. We also observe that jumbo phage infection induces cell elongation in both strains, suggesting a block in cell division. However, while the infected *dagJ-*deficient strain subsequently lyses, the wild-type *Pseudomonas putida* overcomes infection and resumes division and growth. This indicates that DagJ provides direct protection to the bacterium against *Illiduovirus* jumbo phages.

**Importance:** Most phage immune systems are multicomponent, comprising a sensor protein that detects infection and an effector that counteracts it. We show that a single small protein, DagJ, with no predicted links to phage defense, effectively blocks jumbo phage infection. Carried on a prophage, it is extremely efficient, as both sensing and inhibiting infection are achieved by a single 65-amino-acid polypeptide. This discovery broadens the known antiphage landscape and demonstrates the non-exhaustiveness of modern phage defense prediction capacity.

## Introduction

The interaction between bacteria and their infecting viruses can be envisioned as an ongoing confrontation that drives the evolution of host immune mechanisms against lethal phage infection and of phage countermeasures to overcome the host defense. The well-known bacterial antiphage strategies are restriction-modification systems that target invading foreign DNA [1] and CRISPR-Cas systems that confer adaptive immunity upon first contact with a phage [2]. The intensified phage studies over the last decade have revealed multiple new antiviral systems in bacteria that involve a wide range of different strategies for detecting and inhibiting phage infection [3–5]. These new immunity mechanisms include, for instance, defense systems that employ small-molecule signaling to activate antiviral responses [6, 7] and pattern recognition receptors for detecting infection [8, 9]. Many defense systems are multicomponent and use separate proteins for phage sensing and targeting [10, 11]. Yet, there are also systems that integrate sensing and effector activity in just one immunity protein [12, 13].

Many of the anti-phage loci in bacterial chromosomes are clustered into so-called defense islands, which often reside on mobile genomic elements such as transposons, retrons, integrons, or satellites [14, 15]. Prophages, temperate phages integrated into the host genome, also encode anti-phage genes that enhance host survival during phage infection [16, 17]. Notably, by preventing superinfection of its host with other phages, the prophage-encoded anti-phage systems provide mutual benefits not only to the host but also to the prophage itself [18, 19]. Thus, in addition to directly promoting host survival, prophage-encoded defense systems can be exploited as important measures in phage-phage competition [15, 20, 21]. It is therefore not surprising that the immune repertoire of prophages is broad and can confer resistance to diverse phage groups [18, 19, 22, 23].

Our recent studies have focused on the phage resistance of *Pseudomonas putida* PaW85 or KT2440 [24, 25], a Gram-negative rhizosphere bacterium considered a promising host for bioproduction due to its metabolic versatility, high stress tolerance, and adaptability to harsh environmental conditions, but also due to the relatively easy engineering of its genome [26]. *P. putida* contains four cryptic prophages, which make up 2.6% of its chromosome [27] and, depending on conditions, have either negative or positive fitness effects on its host. The negative impact of prophages is illustrated by the fact that the loss of prophage 4 increases the competitive fitness of *P. putida* in the rhizosphere [28]. Also, the presence of prophages is disadvantageous under the conditions of DNA damage, as deletion of all four prophages increases the *P. putida* UV tolerance and resistance to DNA-damaging agents [27]. Our results suggest that the costs associated with prophage carriage can be balanced by the benefits they provide by supporting the phage resistance of *P. putida* [24, 25]. Specifically, screening the CEPEST collection of *P. putida* phages revealed that the absence of four prophages sensitized *P. putida* to many phages in the collection [24]. Analysis of single prophage deletion strains demonstrated that prophages 1, 2, and 3 exhibit anti-phage activity against specific phages in the CEPEST collection, whereas P4 is not involved in phage defense [25]. Using deletion analysis, we identified the two-component RexAB_pp_ phage defense system in the P1 genome, which shares both structural and functional similarities with the lambda RexAB system [25]. Data suggest that, analogously to the lambda RexAB system [29], RexB_pp_ acts as a cell growth-suppressing effector that impairs membrane integrity, whereas RexA_pp_ is required for RexB_pp_ activation. However, unlike what is proposed for lambda RexAB [29], activation of P1-encoded RexAB_pp_ does not appear to cause cell death but rather a growth arrest [25].

We have found that *P. putida* prophage 3 provides strong, about 100 000-fold, defense against the infection of G3 group jumbo phages [25]. Here, we identified a P3-encoded small anti-phage protein, DagJ, that confers high resistance to G3 jumbo phages. While DagJ is only 65 amino acids long, it can fully complement the phage sensitivity of the P3 deletion strain, suggesting that it integrates both phage-sensing and phage-inhibitory capabilities. Our data indicate that DagJ halts the phage infection cycle by inhibiting early transcription of jumbo phage genes.

## Results

### P3 gene PP_5516 offers protection against *Illiduovirus* genus jumbo phages

To identify the P3-encoded locus conferring defence against G3 group *Illiduovirus* jumbo phages, we constructed several *P. putida* deletion strains with different regions of the prophage P3 genome missing (Figure 1A). The three deletion strains, P3ΔL1, P3ΔL2, and P3ΔL3, have increasing numbers of genes removed from the left end of P3 – 15, 33, and 39, respectively. *P. putida* derivative P3ΔL2ΔR3 lacks 33 genes from the left and 3 additional genes from the right end. Phage infection studies revealed that only strain P3ΔL3 became sensitive to G3 jumbo phage infection (Figure 1B). Strain P3ΔL3 lacks six genes (PP_2292, PP_2293, PP_2294, PP_5515, PP_5516, and PP_5517), which are present in the P3ΔL2ΔR3 strain that maintains the anti-phage immunity (Figure 1A). Triple deletion of PP_5515, PP_5516, and PP_5517 abolished the anti-phage defence (Figure 1B). Generation of single deletion strains was possible for PP_5516 and PP_5517, but not for PP_5515. The phage infection experiments with Δ5516 and Δ5517 strains showed that PP_5516 is the main defence gene against G3 phages, as its deletion makes *P. putida* as sensitive to jumbo phages as the prophage P3 deletion strain (Figure 1B). Deletion of PP_5517 also slightly sensitized *P. putida* to jumbo phages. However, when we complemented the Δ5516 and Δ5517 strains with the respective genes, only PP_5516 restored phage resistance in Δ5516, whereas PP_5517 did not complement Δ5517 (Figure 1B). Surprisingly, if an additional copy of PP_5516 was introduced into the genome of the Δ5517 strain, then full protection against G3 phages was restored. This suggested that deletion of PP_5517 slightly compromised PP_5516 expression and that anti-phage immunity is provided solely by PP_5516. This was further confirmed by the ability of PP_5516 to fully complement the phage sensitivity of the prophage P3 deletion strain (Figure 1B). Given that PP_5516 provides immunity against jumbo phages, we named it DagJ (<u>d</u>efense <u>ag</u>ainst jumbo phages). We also performed gene neighborhood analysis to see whether the linkage to PP_5517 is conserved. WebFlaGs [30] did not identify any broadly conserved genetic linkages (Figure S1), further supporting the data that DagJ alone is responsible for both sensing and responding to phage infection.

**Figure 1.**
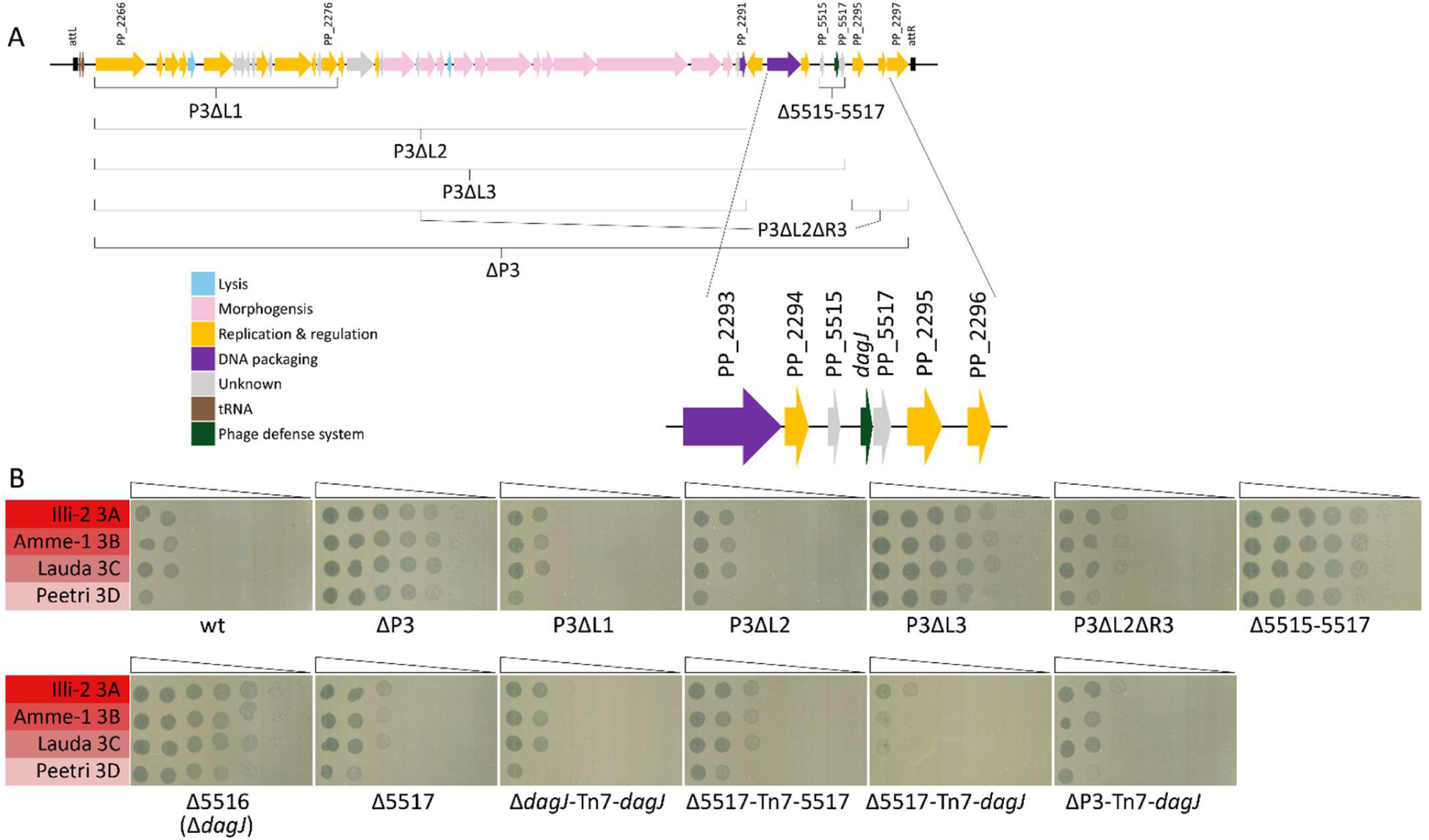
Prophage P3-encoded DagJ (PP_5516) inhibits *Illiduovirus* jumbo phage infection. A. Schematic representation of prophage P3. Genes deleted from various deletion derivatives are indicated with brackets. B. The plating efficiency of G3 genus Illi-2, Amme-1, Lauda, and Peetri phages on *P. putida* wild-type (wt) and its ΔP3, P3ΔL1, P3ΔL2, P3ΔL3, P3ΔL2ΔR3, Δ5515-5517, Δ5516 (Δ*dagJ*), and Δ5517 derivative strains. The complementation strains Δ*dagJ*-Tn7-*dagJ*, Δ5517-Tn7-*dagJ*, and ΔP3-Tn7-*dagJ* each contain the *dagJ* gene inserted into the genome within the minitransposon. The Δ5517-Tn7-5517 strain contains *PP_5517* inserted into the genome within the minitransposon.

### DagJ is a small multimeric protein

In the *Pseudomonas* Genome Database [31], PP_5516 (*dagJ*) is annotated as a 255-nucleotide gene encoding an 84-amino-acid-long hypothetical cytoplasmic protein. BLAST analysis of DagJ did not yield any insights into its potential function, as only hypothetical proteins from different pseudomonads were detected. However, we observed that many protein alignments began at the second methionine codon at position 20 of DagJ, suggesting that the *dagJ* gene may be only 198 nucleotides long and encode a 65-amino-acid-long polypeptide. The AlphaFold 3 prediction of the DagJ structure further supported this possibility, as modeling of both 84- and 65-amino-acid-long proteins yielded a more confident prediction for the shorter protein variant (Figure 2A and 2B). To test which of two possible proteins is involved in phage defence, we generated *dagJ* variants lacking either the first or the second ATG and introduced them into the Δ*dagJ* strain. Phage infection studies showed that deletion of the second ATG, but not the first, abolished DagJ’s ability to complement the Δ*dagJ* strain and protect *P. putida* against Amme-1 jumbo phage (Figure 2C). Thus, the functional phage defence protein is 65 amino acids long and is encoded by the second ATG of the annotated PP_5516 gene.

**Figure 2.**
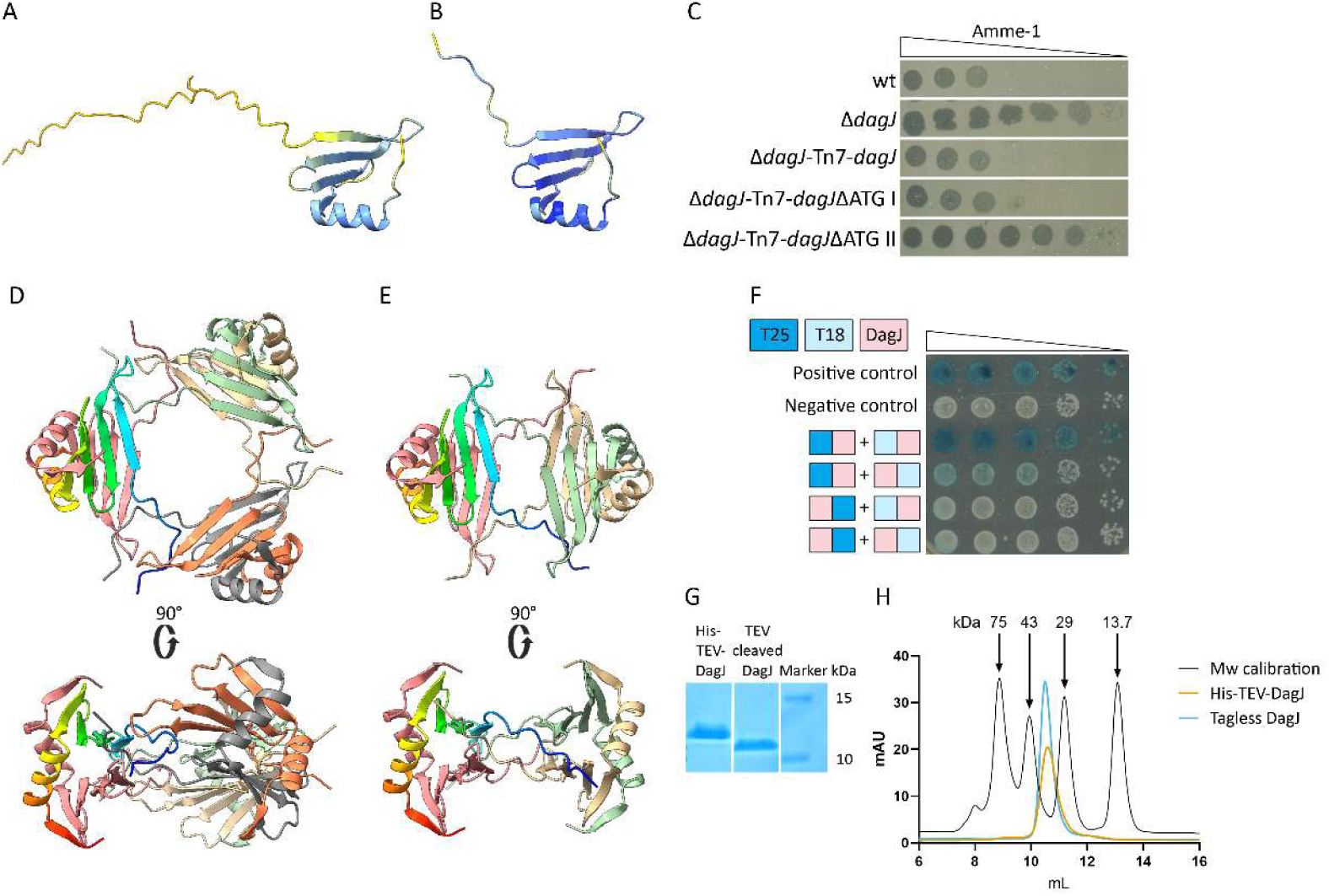
DagJ is a 65-amino-acid-long oligomeric protein. A. AlphaFold 3 model of an 84-amino-acid-long polypeptide of DagJ. B. AlphaFold 3 model of a 65-amino-acid-long polypeptide of DagJ. C. The plating efficiency of 3B Amme-1 phage on *P. putida* wild-type (wt), Δ*dagJ*, and complementation strains Δ*dagJ*-Tn7-*dagJ*, Δ*dagJ*-Tn7-*dagJ*ΔATGI, and Δ*dagJ*-Tn7-*dagJ*ΔATGII. D. AlphaFold 3 model of DagJ hexamer. E. AlphaFold 3 model of DagJ tetramer. 2F. Two-hybrid analysis of DagJ dimerization. The T25 fragment (aa 1-224, dark blue) of *Bordetella pertussis* adenylate cyclase CyaA in plasmid pT25 or the T18 fragment (aa 225-399, light blue) in plasmid pT18 was fused to DagJ (pink) at either the N- or C-terminus. Pairwise combinations of the plasmids were co-transformed into *E. coli cyaA*-defective tester strain BTH101, and 10-fold dilutions of bacteria were spotted on selective media containing ampicillin, kanamycin, X-gal, and IPTG. The negative control contains pT25 and pT18 plasmids without fused proteins, and the positive control contains plasmids pT25-graT and pT18-graA, which express *cyaA* fusions with the toxin GraT and the antitoxin GraA [33]. The plates were incubated for 42 hours at 30 °C. Blue colonies indicate protein interaction. G. SDS-PAGE analysis of purified His-TEV-DagJ and its TEV-protease-cleaved product. H. Analytical SEC chromatogram of His-TEV-DagJ and DagJ. 100 μL of each sample was run on a Superdex 75 10/300 Increase column. The molecular weights of the tagless and His-tagged DagJ monomers are ∼7500 and ∼9000 Da, respectively.

To predict whether DagJ may oligomerize, we modeled homomultimers containing 2-8 copies of DagJ with AlphaFold 3. The best confidence parameters were obtained for a DagJ hexameric configuration (Figure 2D, ipTM = 0.87, pTM = 0.89), but the tetrameric structure is also highly probable (Figure 2E, ipTM = 0.86, pTM = 0.88). The AlphaFold-predicted DagJ hexamer consists of three sandwich-like dimers that form a triangular structure. The possible tetrameric rhombic structure is organized from similar dimers (Figure 2D and E). To test whether DagJ can indeed oligomerize, we used the *in vivo* BACTH assay, which relies on the activation of the *lacZ* reporter in a *cyaA*-deficient strain [32]. DagJ was fused to the N- or C-terminus of both the CyaA T18 and T25 domains, resulting in four plasmids for expression of different fusion proteins. Pairwise co-expression of these CyaA-DagJ fusions confirmed that DagJ can oligomerize (Figure 2F), although only two combinations out of four were positive in the β-galactosidase assay. DagJ self-interaction was not detected when DagJ contained the T25 fragment in its C-terminus (Figure 2F), suggesting a steric hindrance effect of the T25 fragment in this configuration. While the two-hybrid analysis verified that DagJ can dimerize, it does not tell us whether it can assemble into higher-order multimers. To test this, we overexpressed and purified DagJ with an N-terminal His-TEV tag (Figure 2G). The His-TEV tag was cleaved with TEV protease, and both tagless and His-TEV-DagJ were analyzed by size-exclusion chromatography (SEC). Surprisingly, both protein variants passed through the column at similar rates and eluted between the 29- and 43-kilodalton protein standards, indicating that the DagJ oligomer is about 36 kD (Figure 2H). These data are more consistent with the estimate that DagJ exists in solution as a tetramer, as the calculated molecular weights of tagless and His-TEV-tagged DagJ tetramers are 30 and 36 kD, respectively.

As BLAST analysis yielded no hints towards the function of DagJ, we also searched for proteins with a similar structure using FoldSeek. However, all experimentally solved matching structures were of larger proteins, in which DagJ aligned to only a small fragment. The search against the AlphaFold Protein Structure Database (AFDB) identified several small proteins with a similar overall fold, but none had informative functional annotations. Similarity searches of the DagJ tetramer and hexamer models also yielded no insights into the homologous proteins with known function.

### *Illiduovirus* jumbo phage infection causes elongation of host cells

Strong inhibition of phage infection often indicates that phage attachment or entry is inhibited. Given that DagJ has a very strong protective effect against G3 jumbo phages, we thus determined whether the mechanism of immunity might involve inhibition of phage adsorption. However, comparison of Amme-1 phage adsorption on the *P. putida* wild-type and the Δ*dagJ* strain revealed similar adsorption dynamics on both strains (Figure 3A). Next, we used confocal microscopy to study the fate of wild-type *P. putida* and Δ*dagJ* cells after jumbo phage infection. Both strains were infected with phage Illi-2 at an MOI of 5, and confocal microscopy images were captured every 10 minutes during the 300 minutes post-infection. Microscopy showed that Illi-2 infection caused a filamentous cell phenotype, suggesting that the phage can arrest cell division. Interestingly, cell elongation was more pronounced in wild-type bacteria, though this did not result in cell lysis (Figure 3B, Movies S1 and S2). Rather, some of the wild-type filamentous cells began dividing at the end of the experiment, indicating that wild-type bacteria can overcome the phage-induced division block (Figure 3B, Movies S1 and S2). In contrast, almost all Δ*dagJ* cells lysed over the course of the experiment, with the first cells starting to lyse about 100 minutes after the phage infection (Figure 3B, Movies S3 and S4). The infection cycle of G3 jumbo phages is very long, as it takes about 3 hours to detect the initiation of the phage burst when one-step growth curve analysis was applied [34]. In good agreement with that, almost all Δ*dagJ* cells continually lysed during the 300 minutes of the infection with Illi-2 at MOI 5. When strains were infected with phage Illi-2 at an MOI of 1, only some cells started to elongate while many cells resumed dividing (Figures 3B, Movies S5-S8). The proliferating cells were significantly shorter than the infected ones. As with MOI 5, cell lysis was observed only in the case of elongated cells of the Δ*dagJ* strain, while filamentous wild-type *P. putida* cells continued dividing after the transient division block (Figures 3B, Movies S5-S8).

**Figure 3.**
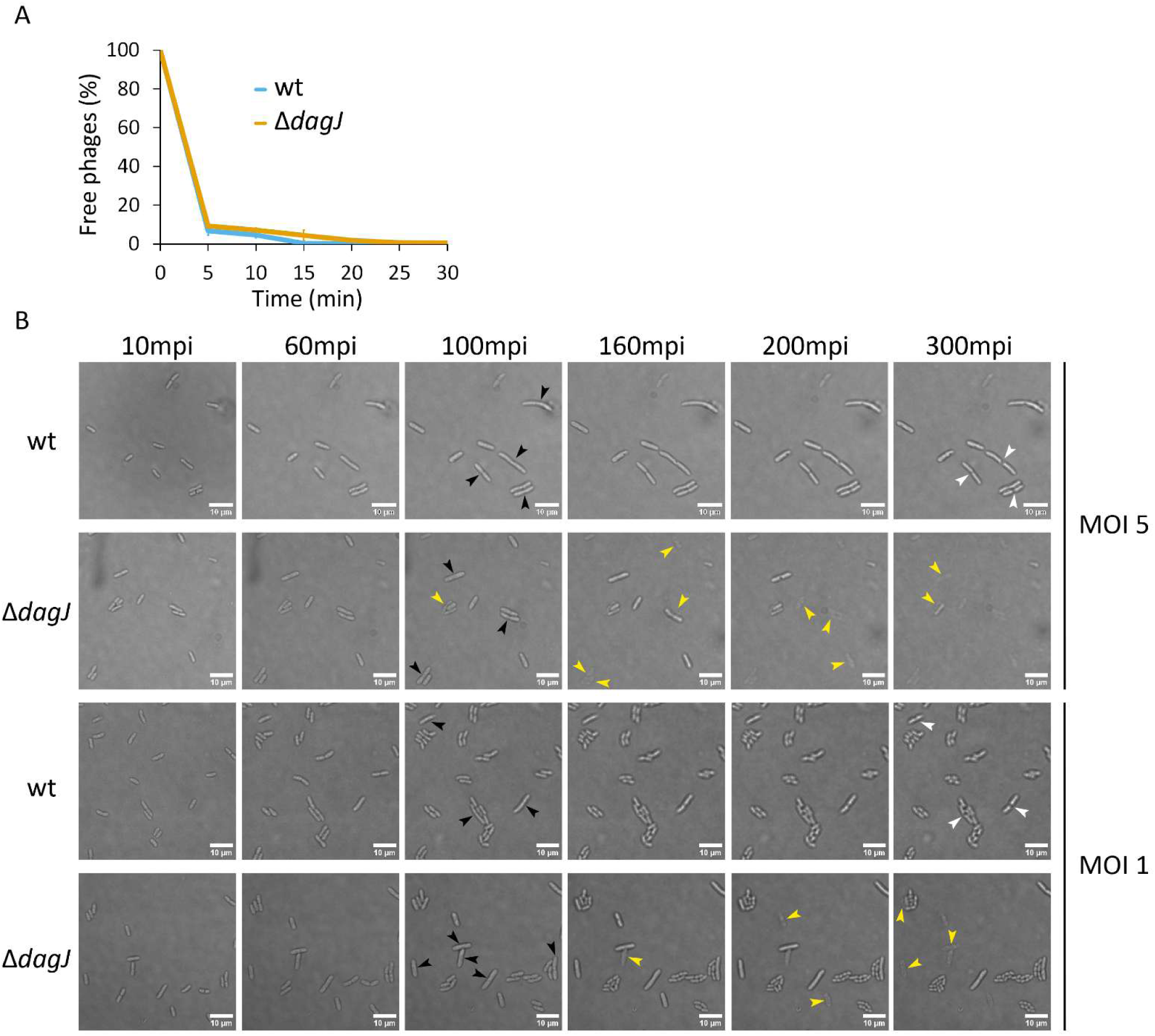
Jumbo phage infection causes elongation of host cells. A. Adsorption of 3B Amme-1 phage to *P. putida* wild-type (wt) and Δ*dagJ* cells. Data from three independent biological replicates are presented. Error bars indicate standard deviation. B. Time-lapse microscopy of *P. putida* wild-type (wt) and Δ*dagJ* cells infected with 3A Illi-2 phage at MOI 5 or MOI 1. Infected cells were imaged on agarose pads every 10 minutes for a total of 300 minutes post-infection (mpi). Elongated cells are indicated with black arrows, lysed cells with yellow arrows, and cells that resume dividing after elongation with white arrows. Scale bars represent 10 μm lengths.

### DagJ inhibits phage gene transcription

Phage-induced morphological changes in wild-type bacteria indicate that DagJ does not interfere with the very first steps of the jumbo phage life cycle: the phage can enter its DNA into wild-type cells and seems also to begin hijacking the cells’ machinery for phage proliferation, as deduced from the cell division block. Given that suppression of cell division is transient in the *P. putida* wild-type, one may hypothesize that DagJ-provided immunity is realized shortly after the phage enters the host cell. As transcription of early genes is the first step after phage DNA injection, we sought to determine whether DagJ can target phage gene transcription. We performed RT-qPCR on RNA isolated from wild-type and Δ*dagJ* strains that were infected with Illi-2 phage at an MOI of 5. For analysis, we selected the *dnaB-*like replicative helicase and the major head protein MHP genes of the Illi-2 phage, which represent early and late genes, respectively. RT-qPCR analysis revealed that both genes were transcribed in the Δ*dagJ* strain with the expected dynamics: the early *dnaB* transcript was abundant at 1 h post-infection, whereas the late MHP-specific RNA was low at 1 h post-infection but abundant at 1.5 h post-infection (Figure 4A). However, expression of *dnaB* was severely suppressed in the *P. putida* wild-type strain, and the MHP-specific transcript was not detected at all (Figure 4A). These data suggest that DagJ inhibits phage gene transcription at early stages. To further investigate the effect of DagJ on phage gene expression, we performed RNA sequencing (RNA-seq) to analyze the transcriptional profiles of phage Illi-2 in *P. putida* wild-type and Δ*dagJ* strains. Based on the RT-qPCR data, total RNA was extracted at 1.5 h post-infection with the Illi-2 phage at an MOI of 5. Reads corresponding to all 235 protein-coding genes of Illi-2 were detected in the Δ*dagJ* strain, and while 203 of these were also found in the wild-type host, their expression levels were on average reduced 150-fold (Figure 4B, Table S1). This shows that DagJ indeed targets the jumbo phage transcription, inhibiting expression of all phage genes. Still, the late transcripts seem most affected, as among the 32 gene transcripts not detected at all, many encode capsid and tail proteins (Figure 4C). Although the least-inhibited phage genes (4-64-fold repressed in wild-type, indicated in blue in Figure 4C) mostly remain functionally uncharacterized, analysis using ESM Atlas [35] identified a putative ADP-ribosyltransferase and a GNAT-family acetyltransferase among them, suggesting potential roles in early infection processes.

**Figure 4.**
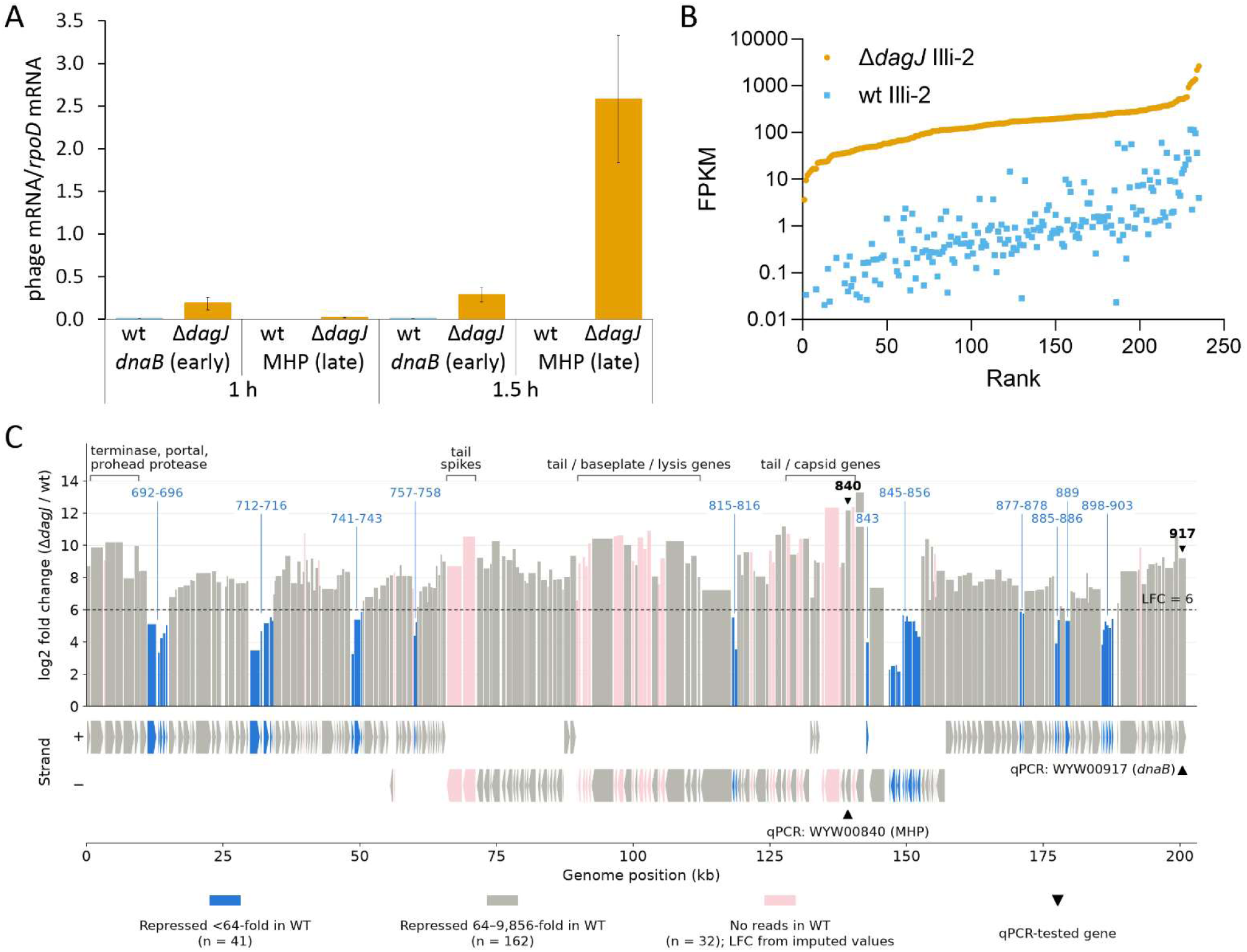
DagJ inhibits phage gene transcription. A. The relative abundance of the Illi-2-encoded *dnaB-* and MHP-specific transcripts in Illi-2-infected (MOI 5) *P. putida* wild-type and Δ*dagJ* strain was determined by qRT-PCR with host *rpoD* as a reference gene. The average of three biological replicates, along with the standard deviation, is presented. B. Illi-2 phage transcript abundances were compared in Δ*dagJ* and wild-type hosts. Genes were ranked by FPKM (Fragments Per Kilobase of transcript per Million mapped reads) in the Δ*dagJ* strain. C. The relative abundances of all Illi-2 transcripts are compared in the Δ*dagJ* strain versus the wild-type in the RNAseq experiment. Column widths correspond to gene lengths. Genes that are less repressed in the wild-type are shown in blue (log2 fold change < 6), genes that are repressed but detected in the wild-type are shown in gray, and genes not detected at all in the wild-type are shown in pink. Arrows indicate the genes measured by qPCR as shown in panel A. Gene numbers correspond to full tags of WYW00###.

### Transcriptome response of *P. putida* to jumbo phage infection

In addition to changes in phage gene expression, we also investigated the transcriptomic responses of the host bacteria. We filtered the differentially expressed gene lists to include only changes of at least 1.5-fold and adjusted P-values below 0.05.

Firstly, comparing the uninfected Δ*dagJ* and wild-type strains, only two genes pass the filtering. As expected, we observe the absence of the deleted *dagJ* gene transcripts, with only 2 spurious reads assigned in a single parallel sample. Transcription of its downstream gene in the operon, PP_5517, is also heavily repressed by the deletion of *dagJ*. No other genes pass the filtering criteria (Table S2). This is not surprising, as we do not expect a small defensive prophage gene to have much effect on the transcription pattern of the uninfected host bacterium.

Interestingly, in the comparison between the phage-infected Δ*dagJ* and the wild-type, only 16 genes were differentially expressed in two strains, despite the diametrically opposite outcomes of Illi-2 infection. We detected 6 upregulated and 10 downregulated genes in the mutant strain (Table 1); however, the measured differences are modest. This indicates that DagJ does not substantially affect the phage’s initial takeover of the host.

**Table 1.** Differentially expressed genes in Δ*dagJ* and wild-type hosts during Illi-2 infection.

| Gene | Fold change (Δ*dagJ* vs WT) | Functional annotation |
|---|---|---|
| PP_0237 | +1.71× | SsuA alkanesulfonate ABC-transporter substrate-binding protein |
| PP_2068 | +4.21× | HlyD/EmrK-family membrane-fusion adaptor of a tripartite efflux system |
| PP_2244 | +1.56× | TauE/SafE-family sulfite exporter |
| PP_2900 | +1.60× | Candidate Fe<sup>2+</sup>/Zn<sup>2+</sup> uptake regulator; provisional assignment |
| PP_3528 | +1.54× | Aliphatic sulfonate ABC-transporter substrate-binding protein |
| PP_5167 | +1.74× | Alpha/beta hydrolase; substrate and specific function unresolved |
| PP_t03 | −1.52× | Threonine tRNA gene |
| PP_1017 | −1.57× | Carbohydrate ABC-transporter permease |
| PP_1957 | −1.60× | PDR/VanB-family 2Fe–2S oxidoreductase; possible redox/metabolism role |
| PP_2698 | −1.69× | Methionine synthase (MetE) |
| PP_5575 | −1.54× | DUF1795 protein; candidate T6SS-associated adaptor |
| PP_3678 | −1.77× | Site-specific integrase; mobile-element function |
| PP_t60 | −2.50× | Serine tRNA gene |
| PP_RS21240 | −1.83× | Hypothetical protein; no confident specific function assigned |
| PP_5586 | −1.52× | EppA-like EPS-associated small membrane protein |
| PP_RS28960 | −1.79× | HAMP-domain methyl-accepting chemotaxis protein, TlpQ-like |

The highest upregulation in infected Δ*dagJ* compared to the wild-type host is the 4.2-fold increase of PP_2068 (Table 1), a putative periplasmic adaptor of an efflux pump. However, the overall expression levels, as judged by the FPKM values (Table S3), are extremely low, rendering the biological relevance of the measured change questionable.

The list of differentially expressed genes suggests sulfur metabolic rearrangements in the Δ*dagJ* strain. The upregulated genes include PP_0237 (SsuA), PP_2244 (TauE-like protein), and PP_3528 (ABC transporter substrate-binding protein). SsuA and PP_3528 are annotated as sulfonate-binding proteins of ABC transporters, and PP_2244 is a putative TauE/SafE-family sulfite export protein. In the same broad category, the methionine synthase MetE (PP_2698) is downregulated. These do not represent complete pathways, though, so the actual response is likely limited in scope.

Among the genes with lower expression in the mutant are also the serine and threonine tRNA genes (Table 1). However, our standard RNA-seq experiment can be confounded by changes in tRNA nucleoside modification patterns [36] and therefore is not guaranteed to be directly quantitative in this case.

While the between-strains comparison during phage infection showed remarkably few differences, looking at the within-strain responses to Illi-2 phage revealed large-scale transcriptional reorganization of host genes. Keeping the cut-off at 1.5-fold change and a significance threshold of p_adj_ < 0.05, phage infection results in the altered expression of 1426 (641 up, 785 down) genes in the wild-type strain and 1407 genes (645 up, 762 down) in the Δ*dagJ* mutant (Tables S4, S5).

To find concerted gene responses, we performed KEGG pathway enrichment analyses using the filtered gene list as the input. These indicate that in both strains, lipopolysaccharide biosynthesis genes are enriched among the upregulated genes during phage infection. Even though very few genes were differentially expressed between the two infected strains overall, three additional KEGG categories met the significance threshold in the wild-type but not in Δ*dagJ*: amino acid and cofactor synthesis and general metabolic pathways (Figure 5A, B). The downregulation pattern is even more similar between the two strains, showing infection-caused repression of amino acid degradation and carbon metabolism (Figure 5C, D).

**Figure 5.**
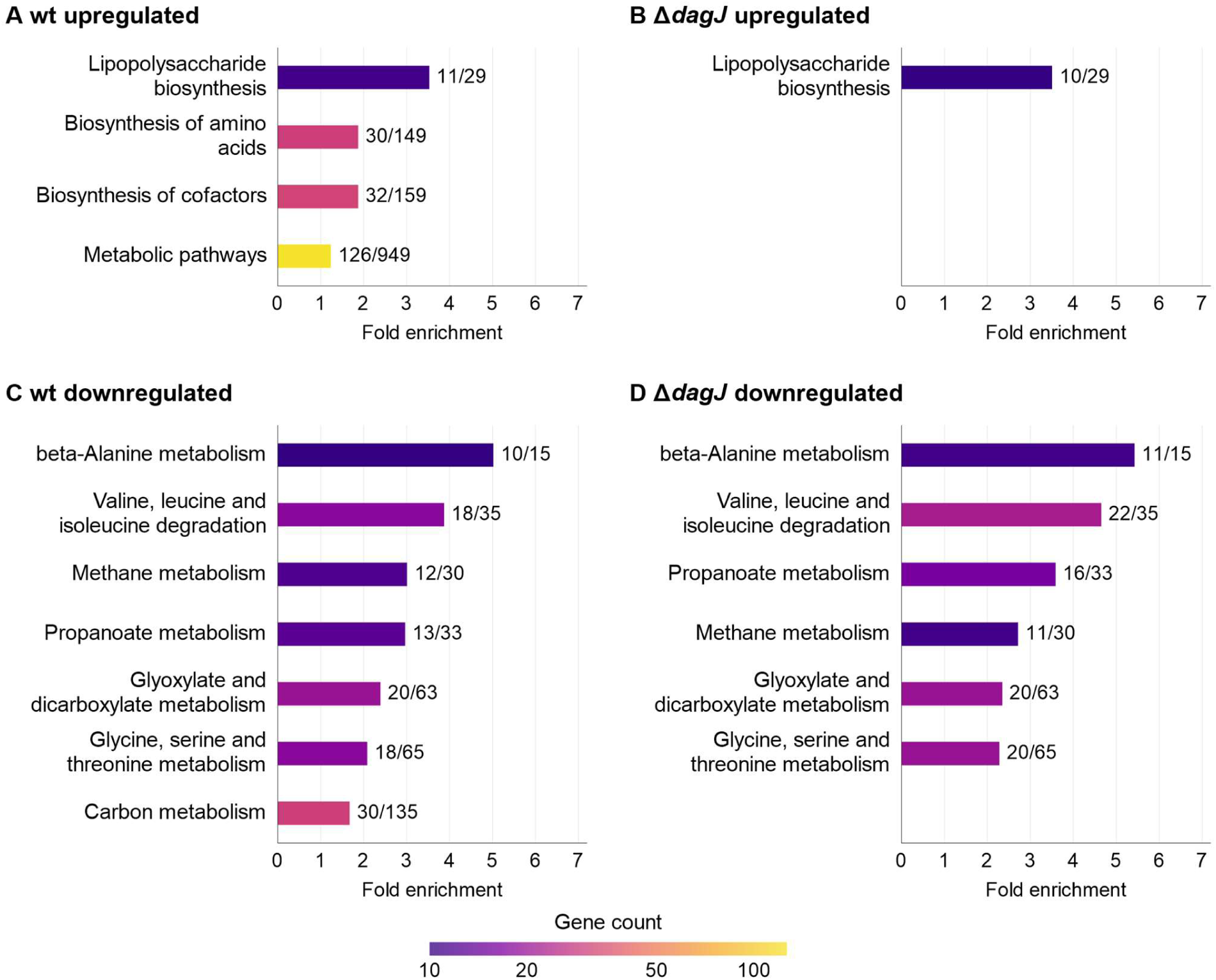
KEGG enrichment analysis of host transcriptome changes during Illi-2 infection. Enrichment among upregulated genes in wild-type (A) and Δ*dagJ* (B), and downregulated genes in wild-type (C) and Δ*dagJ* (D) relative to the corresponding noninfected cells is shown. Bar lengths represent fold enrichment; colors indicate the number of differentially expressed genes assigned to each pathway. Bar labels show the number of differentially expressed genes/the total number of host genes assigned to each pathway.

Given that Illi-2 infection causes a cell-division block, we specifically examined whether a set of genes implicated in cell-division regulation might be affected by the phage. RNA-seq data revealed a general trend of upregulation among these genes in both strains; however, the effects are modest (Table S6). The largest change is the 3-fold induction of *mtgA*, a peptidoglycan-synthesis glycosyltransferase that localizes to the division site [37]. While most genes show slight upregulation, it is notable that genes encoding divisome components, *ftsL, ftsZ,* and *ftsI*, are rather downregulated in both strains. Even though the differences are small and not always statistically significant, this finding is consistent with the infection-caused cell elongation phenotype. At the same time, the observed slight upregulation of several cell division-related genes may reflect a cellular response to compensate for the inhibition of cell division (Table S6).

Together, the RNA-seq data indicate that jumbo phage infection induces extensive, broadly similar alterations in both the *P. putida* wild-type and the Δ*dagJ* strain, which may signify a similar takeover of the host at the beginning of infection.

## Discussion

This study revealed a prophage-encoded antiviral mechanism in *P. putida*, in which a single small protein blocks phage development by inhibiting its transcription. With this, DagJ provides strong protection against all *Illiduovirus* jumbo phages of the CEPEST collection. The finding that jumbo phage-infected DagJ-possessing bacteria remained protected against lysis shows that DagJ confers direct protection to the bacterium.

DagJ interferes with phage development at an early stage of infection by severely inhibiting the expression of early genes, and even more so of late ones. However, despite this early interference by DagJ, the phage infection initially causes significant changes not only in the phage-sensitive mutant but also in wild-type *Pseudomonas putida*. First, infection-induced elongation of both Δ*dagJ* and wild-type cells indicates that immediately after entry into the bacterium, the *Illiduovirus* family jumbo phages block cell division. A cell division inhibition phenotype has been described for several phage infections. For instance, coliphages T5 and T7 encode Hdi and Gp0.4 proteins, respectively, which disrupt Z-ring assembly by directly binding to the major cell division protein FtsZ, resulting in division block [38, 39]. To the best of our knowledge, only one jumbo phage has been described to date as causing filamentation of infected cells. Namely, similar to the Illi-2 phage, the *E. coli* jumbo phage Sharanji infection induced cell elongation; however, unlike Illi-2, Sharanji also caused bulging regions to emerge in the filament, where cell lysis appeared to occur [40]. Given that *Illiduovirus* jumbo phages have a very long infection cycle (Figure 3B; Lewanczyk, Hinnu et al. 2026), blocking cell division may be necessary to allow sufficient time for proper phage propagation and maturation. Second, transcriptomic analysis of Illi-2-infected bacteria revealed that jumbo phage infection profoundly alters host transcript levels in both the wild-type and the Δ*dagJ* mutant. The extremely concordant host transcriptome response indicates that the jumbo phage initiates host takeover in a largely similar manner in both wild-type *Pseudomonas putida* and the Δ*dagJ* strain, as evidenced by only a few differences between the transcriptomes of the two phage-infected strains. This suggests that these infection-induced changes must occur within a narrow time window before DagJ inhibits phage gene transcription. Considering that all phage transcripts were drastically inhibited in wild-type bacteria, it is reasonable to conclude that phage-mediated reprogramming of the host transcriptome is not caused by de novo synthesized phage proteins but rather by factors injected together with phage DNA. Many phages carry effector proteins in their capsids, which enable quick takeover of the host immediately after phage genome entry. For instance, along with its genome, coliphage T4 injects an Alt protein that ADP-ribosylates the host RNA polymerase, redirecting it toward transcription of phage genes [41, 42].

RNA sequencing data show that while DagJ severely inhibits phage transcription, it does not significantly interfere with host gene expression, as only a few DagJ-deficiency-specific changes were detected in the host transcriptome. How, then, does DagJ distinguish between the transcriptional processes of host and phage genes? Currently, we do not know the exact target or trigger of DagJ. Despite several efforts, we could not detect phage mutants capable of escaping the defense conferred by DagJ, suggesting that the DagJ target is essential for phage development. The peculiarity about DagJ-mediated anti-phage activity is that a single small protein should both detect phage infection and implement countermeasures against it. Such a minimalistic two-in-one activity is uncommon among phage defense systems, which usually rely on multicomponent systems comprising separate phage sensor and effector proteins. Still, some one-component defense systems have been described, and the *Pseudomonas aeruginosa* prophage-encoded Rip1 is an interesting example among them [12]. The small Rip1 protein is harmless to the host until it detects oligomeric ring-forming phage proteins, which serve as a scaffold for Rip1 to assemble into a membrane-disrupting pore, resulting in infection abortion [12]. DagJ is not a toxic protein, nor does it compromise the host during phage infection. Therefore, DagJ should directly recognize and act on certain phage-derived molecules or complexes, most probably the early phage transcription machinery. Many jumbo phages encode their own RNA polymerases for phage gene transcription [43]. However, *Illiduovirus* jumbo phages lack an RNA polymerase gene but possess a σ^70^-family sigma factor, which is characteristic of Group 2 jumbo phages [44]. It is therefore highly feasible that this jumbo phage-encoded sigma factor binds the host RNA polymerase and directs it to transcribe the phage-specific promoters. Considering the DagJ-mediated anti-phage effect, we propose that DagJ may recognize this phage-specific transcription complex, thereby enabling it to specifically inhibit phage gene transcription.

While shutoff or reprogramming of host transcription is a common strategy that phages use for host takeover [41, 45], inhibition of phage transcription as an anti-phage mechanism is less described [45]. Still, bacterial viperins have been shown to inhibit phage transcription by producing RNA chain-terminating modified ribonucleotides that specifically suppress viral RNA polymerase, while bacterial RNA polymerase remains unaffected [46]. Also, the temperate coliphage HK022 can prevent phage λ superinfection by shutting down λ early gene expression. Namely, HK022 encodes a Nun transcription arrest factor that specifically interferes with RNA polymerase translocation at λ nut sites, thereby causing premature transcription termination [47]. The latter illustrates the use of phage-encoded systems in phage-phage competition. Given that *dagJ* is a very small gene, its carriage most likely does not impose a significant fitness cost to the phage. Therefore, it seems to serve as an ideal phage-encoded defense against competing phages.

## Material and Methods

### Bacterial strains, plasmids, phages, and growth conditions

The bacterial strains, plasmids, and phages used are listed in Table S7. All strains constructed in this study are derivatives of *P. putida* PaW85 [48], which is isogenic to KT2440 [49]. Bacteria were grown in lysogeny broth (LB). If selection was necessary, the growth medium was supplemented with kanamycin (50 µg mL^-1^), ampicillin (100 µg mL^-1^), or gentamycin (10 µg mL^-1^) for *E. coli*, and benzylpenicillin (1500 µg mL^-1^), kanamycin (50 µg mL^-1^), or gentamycin (10 µg mL^-1^) for *P. putida*. *E. coli* was incubated at 37 °C and *P. putida* at 30 °C, except for phage infection experiments, which were conducted at 20 °C. Bacteria were electrotransformed according to the protocol of Sharma and Schimke [50].

### Construction of strains and plasmids

The *P. putida* PaW85 deletion strains were constructed using a homologous recombination-based protocol that generates scarless deletions [51, 52]. The pEMG- and pSNW2-based plasmids containing deletion loci were created by joining the upstream and downstream regions of the DNA fragment intended to be deleted by overlap extension PCR, followed by restriction cloning. Plasmids generated are listed in Table S7, and oligonucleotides used in PCR amplifications are listed in Table S8. For complementation of deletion strains with *dagJ* or PP_5517, the genes were PCR-amplified and cloned into pGP-miniTn7-ΩGm as a NotI-KpnI fragment. For the generation of *dagJ*ΔATGI and *dagJ*ΔATGII gene variants, the site-directed mutagenesis of *dagJ* was performed using overlap extension PCR and mutant primers. The obtained miniTn7 delivery plasmids pGPTn7-*dagJ*, pGPTn7-5517, pGPTn7-*dagJ*ΔATGI, or pGPTn7-dagJΔATGII were co-electroporated together with the puXBF13 helper plasmid into Δ*dagJ*, Δ5517, or ΔP3 strains.

Gentamycin-resistant bacteria were selected, and the miniTn7 insertion into the *glmS* locus was verified by PCR. Expression plasmids for two-hybrid analysis were constructed by fusing DagJ to either end of T18 and T25 fragments of CyaA adenylate cyclase by employing Gibson assembly. For protein purification, the expression plasmid with N-terminally His_6_-TEV-tagged DagJ was engineered by amplifying both the insert and the vector by PCR and joining them by Gibson assembly.

### Plaque assays

Bacteria were grown in LB medium overnight at 20 °C. The bacterial cultures were diluted 15-fold into fresh LB medium and grown until OD_580_∼1 at 20 °C. To create a bacterial lawn, 200 µL of the bacterial culture was mixed with 5 mL of melted 0.3% LB agar medium (42 °C) containing 10 mM CaCl2 and overlaid onto 1.5% LB agar plates containing 0.03 µg/mL ciprofloxacin. 1.5 µL drops of tenfold-diluted phage lysates were spotted onto bacterial lawns. Plates were incubated overnight at 20 °C. The formation of plaques was assessed.

### Bioinformatic analysis

Preliminary data on the PP_5516 gene were obtained from the Pseudomonas Genome Database [31]. Sequence homology searches were performed using NCBI BLAST (https://blast.ncbi.nlm.nih.gov/Blast.cgi). The AlphaFold 3 server [53] was used to generate protein structure models, and UCSF ChimeraX [54] was used to visualize the results. Structural similarity searches and alignments were performed using Foldseek [55]. Additional protein function predictions were performed using ESM Atlas, available through the Biohub platform (https://biohub.ai/, [35]).

### Bacterial two-hybrid assay

The adenylate cyclase-deficient *E. coli* reporter strain BTH101 was co-electroporated with two recombinant plasmids encoding hybrid proteins in which *dagJ* was fused with either T25 or T18, i.e., fragments of *Bordetella pertussis* adenylate cyclase [32]. Co-transformants were grown for 1 hour in LB medium, then serially diluted 10-fold and spotted on LB agar plates supplemented with 0.5 mM IPTG, X-gal (100 μg/mL), and the antibiotics kanamycin and ampicillin. Plates were incubated at 30 °C for up to 72 hours before imaging.

### Protein expression and purification

For His_6_-TEV-DagJ purification, *E. coli* BL21(DE3) cells carrying the pET-His-TEV-dagJ plasmid (Supplementary Table 1) were pre-grown overnight in liquid LB medium containing ampicillin at 37 °C and then diluted into 500 mL of LB medium containing ampicillin to an initial optical density at 580 nm (OD_580_) of approximately 0.1. Bacteria were grown at 37 °C until OD_580_ of approximately 1, after which the temperature was lowered to 25 °C and IPTG (final concentration of 0.5 mM) was added to induce His_6_-TEV-DagJ production. After overnight induction, cells were pelleted, resuspended in buffer A (50 mM Tris, pH 8.5, 300 mM NaCl, 300 mM KCl, 1 mM TCEP), and stored at -80 °C. For protein purification, cells were thawed, and 400 µg of lysozyme was added before sonication. Then, DNase I (10 U) was added, and the lysate was cleared by centrifugation, filtered through a 0.45 µm filter, and loaded onto a 1 mL cobalt resin gravity flow column (Thermo Scientific) equilibrated with buffer A. After loading the sample, the column was washed with buffer A containing 5 mM imidazole, and pure His_6_-TEV-DagJ was eluted with buffer A containing 250 mM imidazole. Protein purification was performed on ice. The protein was concentrated using an Ultracell 30 kDa cut-off centrifugal filter and transferred to a Superdex 75 Increase 10/300 GL (Cytiva Life Sciences) SEC Column, equilibrated in buffer A. Fractions containing His_6_-TEV-DagJ were collected. The His_6_-tag was cleaved with TEV protease in a 1:150 molar ratio overnight at 20 °C. The cleaved DagJ was purified by running the mixture through a gravity flow cobalt resin column equilibrated with buffer A.

### Phage adsorption

For phage adsorption measurements, exponential-phase bacteria (OD_580_∼1) grown in LB at 20 °C were used. Bacterial cultures were diluted to an OD_580_ of ∼0.5, supplemented with 10 mM CaCl_2_, and infected with phage at an MOI of 0.1. The control mixture contained phages but lacked bacteria. Samples of 100 μL were taken every 5 or 10 min and subjected to immediate centrifugation (12 100 × *g*, 45 s). The supernatant was serially diluted 10-fold in SM buffer, and 1.5 μL of each dilution was spotted onto the bacterial lawn of a sensitive Δ*dagJ* strain. Phage plaques were counted after the plates were incubated overnight at 20°C, and the EOP of unabsorbed phages was calculated.

### Microscopy

Bacteria were grown overnight in LB medium at 20 °C. The bacteria were diluted 15-fold into fresh LB medium supplemented with 10 mM CaCl_2_ and grown until OD_580_∼1 at 20 °C; the cells were concentrated 4X by centrifugation, resuspended, and mixed with phage Illi-2 in equal volumes. The MOI was either 5 or 1. After 7 min of infection, 1.5 μL of the mixture was transferred onto a 1% agarose pad (1:1 mix of low-melt: high-melt agarose) in 1X M9 and 0.5X LB medium and screened with a wide-field microscope (Olympus BX61 Fluorescence Microscope, 100× magnification) as a time-course imaging in 10 min intervals up to 300 min. Microscopy images were analyzed with ImageJ software.

### RT-qPCR

For RT-qPCR analysis, primers were designed that amplify two different phage Illi-2 genes: the *dnaB*-like replicative helicase, which represents early genes, and the major head protein MHP, which represents late genes (Supplementary Table 2). Bacteria were grown overnight in LB medium at 20 °C. The bacteria were diluted 15-fold into fresh LB medium supplemented with 10 mM CaCl_2_ and grown until OD_580_∼1 at 20 °C. Bacteria were infected with phage Illi-2 at an MOI of 5 at 20 °C. Total RNA was extracted at 1 h or 1.5 h post-infection using the NucleoSpin RNA Mini kit for RNA purification (Macherey-Nagel) following the manufacturer’s protocol. An additional DNase treatment step was conducted after RNA extraction. The RT-qPCR assay was performed on the Rotor-Gene Q system (QIAGEN) using SOLIScript® 1-step SolisGreen® Kit 2.0 (Solis Biodyne) according to the manufacturer’s protocol. For each reaction, 10 ng of total RNA was used. Raw data were analyzed using the Rotor-Gene Q software v. 2.02 (QIAGEN), and mRNA amounts were calculated with LinRegPCR software v. 2013.0 [56]. Data from three independent biological replicates were averaged and normalized against *rpoD* levels.

### RNA seq analysis

Bacteria were grown overnight in LB medium at 20 °C. The bacteria were diluted 15-fold into fresh LB medium supplemented with 10 mM CaCl_2_ and grown until OD_580_∼1 at 20 °C. Bacteria were infected with phage Illi-2 at an MOI of 5 at 20 °C. Total RNA was extracted at 1.5 h post-infection using the NucleoSpin RNA Mini kit for RNA purification (Macherey-Nagel) following the manufacturer’s protocol. Two additional DNase treatment steps were conducted after RNA extraction. RNA was stored at -80 °C. Four independent replicates were performed for each group. RNA sequencing was performed by Novogene, including sample quality control, rRNA removal, and library preparation. Sequencing output was over 2 Gb per sample, with 97-98% of bases reaching Q30 quality. Read alignment to the reference genomes, gene expression quantification, and assignment to KEGG categories were performed by Novogene. Differential expression was defined as p_adj_ < 0.05 and ≥1.5-fold change. The data has been deposited in ENA as PRJEB131347.

## Acknowledgements

This work was supported by the Estonian Research Council (grant PRG1431 to RH, and STP39 to AA) and by the European Union (ERC-StG, PhaBacArms, grant no 101116205 to HT; Views and opinions expressed are, however, those of the author(s) only and do not necessarily reflect those of the European Union or the European Research Council Executive Agency. Neither the European Union nor the granting authority can be held responsible for them).

